# Quantitative transcriptomic benchmarking and establishment of a human mesenchymal stem cell model for EWS::FLI1 structure-function studies

**DOI:** 10.64898/2026.12.07.771971

**Authors:** Saravana P. Selvanathan, David V. Allegakoen, Jeffrey A. Toretsky

## Abstract

Ewing sarcoma is a pediatric bone and soft tissue cancer driven by the fusion transcription factor EWS::FLI1 and thought to arise from mesenchymal stem cells (MSCs). EWS::FLI1 results from a chromosomal translocation that fuses the low-complexity domain (LCD) of the RNA-binding protein EWS with the DNA-binding domain of FLI1. The resulting fusion protein has emergent properties, such as binding to GGAA microsatellites to drive *de novo* enhancer formation and interacting with a distinct complement of proteins from wildtype FLI1, which have been attributed to its intrinsically disordered LCD. Performing structure-function studies of the fusion protein has been challenging. Ewing sarcoma cell lines notably do not tolerate sustained overexpression or knockdown of the fusion protein. Primary MSCs similarly fail to tolerate long-term EWS::FLI1 expression and, while several MSC models have been shown to gain anchorage-independent growth, the extent to which they adopt a Ewing-like molecular state remains unclear. Here, we develop a quantitative framework for evaluating EWS::FLI1-induced transcriptomic reprogramming through unsupervised factor analysis models trained on gene expression and splicing from human MSCs and Ewing sarcoma cell lines. CRISPR-engineered *TP53/CDKN2A/STAG2*-knockout MSC models achieve a Ewing-like transcriptomic state with endogenous translocation yet are not amenable to engineering of fusion protein structure-function variants. In contrast, EWS::FLI1 overexpression models are, in principle, suitable for structure-function studies; however, a recent embryonic MSC overexpression model fails to recapitulate Ewing-like gene expression and splicing despite reported tumorigenicity *in vivo*. To address this gap, we establish an immortalized human MSC model expressing HPV16 E6/E7 and human TERT (hMSC-E6E7T) that stably expresses EWS::FLI1, retains wildtype STAG2, upregulates CD99, and demonstrates anchorage-independent growth. EWS::FLI1 expression shifts hMSC-E6E7T gene expression (40% of MSC-to-Ewing span) and splicing (38% of span) towards Ewing sarcoma, induces opening of several thousand Ewing-accessible chromatin sites, and deposits *de novo* H3K27ac marks at canonical target loci. Importantly, EWS::FLI1 activity in this background is not fully saturated, enabling detection of both gain- and loss-of-function EWS::FLI1 variants.

## Introduction

Ewing sarcoma is a pediatric bone and soft tissue cancer thought to arise from mesenchymal stem cells (MSCs)1,2. It is characterized by a chromosomal translocation^3^ fusing the N-terminal low-complexity domain (LCD) of the RNA-binding protein EWS with the C-terminal DNA-binding domain and flanking disordered regions of an ETS transcription factor, most often FLI1. The resulting fusion protein EWS::FLI1 exhibits emergent properties, binding to and inducing *de* novo enhancer formation at repetitive GGAA microsatellites^4,5^ rather than the characteristic single GGAA sites of wildtype FLI1 and interacting with a distinct complement of proteins^6–9^. Both properties, along with biomolecular condensate formation, have been attributed to the N-terminal LCD.

The N-terminal LCD of EWS and EWS::FLI1 is intrinsically disordered. As the nomenclature implies, such regions do not adopt stable structures, instead sampling a dynamic ensemble of conformations governed by an intrinsic molecular grammar^10–12^. Understanding how specific sequence features within the intrinsically disordered regions of EWS::FLI1 drive pathologic phase separation, protein interactions, and downstream activity requires testing LCD variants in a physiologically relevant system.

Ewing sarcoma cell lines notably do not tolerate overexpression or long-term depletion of endogenous EWS::FLI1^13^, making structure-function experiments challenging. MSCs, as the putative cell of origin^1,2^, provide an alternative system for testing the effects of EWS::FLI1 variant constructs on proliferation, oncogenic transformation, and specific molecular functions. However, primary MSCs similarly do not tolerate long-term expression of EWS::FLI1^14^. While several MSC overexpression models have been described in the literature and shown to exhibit clonogenic growth or tumorigenicity^14–18^, the extent to which these recapitulate a Ewing-like molecular state remains unclear. More recent CRISPR-engineered endogenous translocation models have been proposed to be accurate molecular representations of Ewing sarcoma^19^; however, such approaches are not suited for systematic testing of multiple variants.

Here, we develop a quantitative benchmark for Ewing-like gene expression and splicing. We show that a recently published ectopic EWS::FLI1 overexpression model in embryonic MSCs fails to recapitulate a bona fide Ewing-like transcriptomic state even though it is reported to form tumors *in vivo*. To address this gap, we establish a human MSC (hMSC) background expressing HPV16 E6/E7 and human TERT (hMSC-E6E7T) that tolerates EWS::FLI1 expression. These modified hMSCs expressing EWS::FLI1 form anchorage-independent colonies and achieve a Ewing sarcoma-like gene expression and splicing state. Finally, we show that the E6E7T model shifts chromatin accessibility and active cis-regulatory chromatin towards a Ewing-like state. Together, these data support the hMSC-E6E7T background as a strong baseline for EWS::FLI1 structure-function studies.

## Results

### Establishing a transcriptomic benchmark for MSC models of Ewing sarcoma

Prior studies establishing MSC models of Ewing sarcoma have relied on statistical significance metrics rather than effect size to demonstrate EWS::FLI1-induced transcriptomic reprogramming^14,15,17^. To evaluate MSC models more quantitatively, we trained separate unsupervised factor analysis models on gene expression and alternative splicing profiles from public RNA-seq datasets of donor-derived mesenchymal stem cells (n = 35) and Ewing sarcoma cell lines (n = 52) (Fig. 1A). The resulting expression and splicing scores each completely separated Ewing sarcoma cell lines from MSCs (both p = 7.9×10^-25^, Fig. 1A).

**Figure 1.**
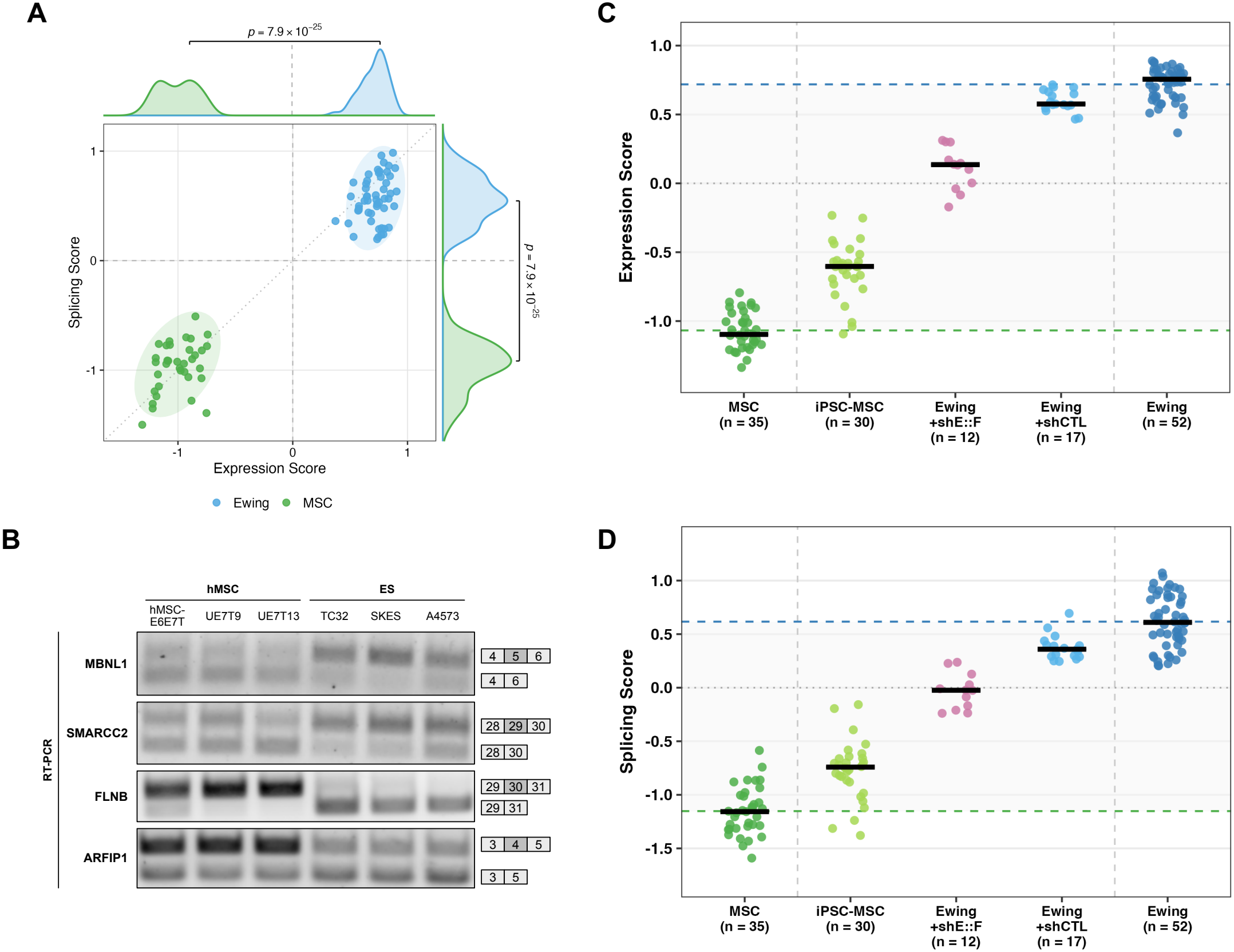
Unsupervised factor analysis models separate Ewing sarcoma and mesenchymal stem cells by expression and splicing. (A) Unsupervised models trained on gene expression and on splicing separate Ewing samples from mesenchymal stem cells (MSCs) (*p* = 7.9 × 10^−25^). (B) RT-PCR validation of strongly weighted cassette exons identified by the splicing model in three human MSC (hMSC) lines and three Ewing (ES) cell lines. (C, D) Validation cohorts of iPSC-derived MSCs and Ewing sarcoma cell lines with a control shRNA cluster with their respective training cell types in both (C) expression and (D) splicing. Ewing lines with silencing of EWS::FLI1 are shifted toward MSCs in both (C) expression and (D) splicing.

The top positive weights of the expression model corresponded to known EWS::FLI1 target genes (e.g. *BCL11B, PRKCB, FEZF1, NELL2*), while negative weights corresponded to MSC surface markers (*CD59, ANPEP, CD151*) and EWS::FLI1 repressed mesenchymal genes (*IGFBP7, TGFBI, THBS1*) (Fig. S1A). Similarly, the top weights of the splicing model captured previously reported Ewing-associated alternative splicing events (e.g. *ADD3*^20^, *FLNB*^8^) (Fig. S1B). To experimentally validate additional events identified by the splicing model, we performed RT-PCR for selected cassette exons across three immortalized hMSC lines (hMSC-E6E7T, UE7T9, and UE7T13) and three Ewing sarcoma cell lines (TC32, SKES, and A4573) (Fig. 1B). Consistent with the model weights, Ewing sarcoma cells preferentially included cassette exons in *MBNL1* (exon 5) and *SMARCC2* (exon 29) and excluded exons in *FLNB* (exon 30) and *ARFIP1* (exon 4) (Fig. 1B).

To further validate the two models, we projected validation datasets consisting of iPSC-derived MSCs (n = 30) and Ewing sarcoma cell lines with control (n = 17) or EWS::FLI1 knockdown (n = 12) (Fig. 1C, D). To express shifts on an interpretable scale across cohorts, we quantified mean score differences (Δ) as a percentage of the MSC-to-Ewing training mean span. iPSC-derived MSCs were less mesenchymal than the donor-derived MSCs in the training dataset in terms of both expression (Δ = 25%, p = 7.2×10^-13^; Fig. 1C) and splicing (Δ = 21%, p = 1.7×10^-7^; Fig. 1D). Ewing sarcoma cell lines with control knockdown (shCTL) clustered closely with Ewing cell lines within the training data at the levels of expression (Fig. 1C) and splicing (Fig. 1D), while cell lines with EWS::FLI1 knockdown (shE::F) shifted significantly toward a more mesenchymal state in both expression (Δ = -27%, p = 3.9×10^-8^, Fig. 1C) and splicing (Δ = -23%, p = 3.9×10^-8^, Fig. 1D). Together, these data suggest that our expression and splicing scores capture differences between Ewing sarcoma cells and MSCs and that they are modulated by the fusion protein.

### Evaluating published MSC models of Ewing sarcoma

We next projected the recent CRISPR-engineered translocation models^19^ published by Sole and colleagues (Fig. 2A, B). The first set of models was generated from human embryonic stem cell (hESC)-derived mesenchymal progenitor cells (hMPCs) engineered with the *EWSR1::FLI1* Type 1 chromosomal translocation along with *TP53* and *CDKN2A* knockout, either with or without additional *STAG2* knockout (n = 6 per genotype). Both *STAG2* wildtype (Δ = 15% expression, 24% splicing; both p = 0.024) and STAG2-null (Δ = 40% expression, 27% splicing; both p = 0.024) models were more Ewing-like than the parental hMPCs (n = 3) in both expression and splicing (Fig. 2A, B). Interestingly, STAG2 loss conferred an additional shift towards the Ewing state in expression (Δ = 25%, p = 0.0022), but not in splicing (Δ = 2.8%, p = 0.39) (Fig. 2A, B). The second set of models was generated from primary bone marrow-derived MSCs from a patient with Ewing sarcoma using a similar approach. Isolated *TP53*/*CDKN2A*/*STAG2*-null clones and derived tumor xenografts (n = 34) were substantially more Ewing-like than parental *TP53/CDKN2A/STAG2*-knockout cells lacking the translocation (n = 6) in both expression (Δ = 65%, p = 5.2×10^-7^) and splicing (Δ = 34%, p = 5.2×10^-7^), reaching scores within the range of Ewing sarcoma cell lines (Fig. 2A, B).

**Figure 2.**
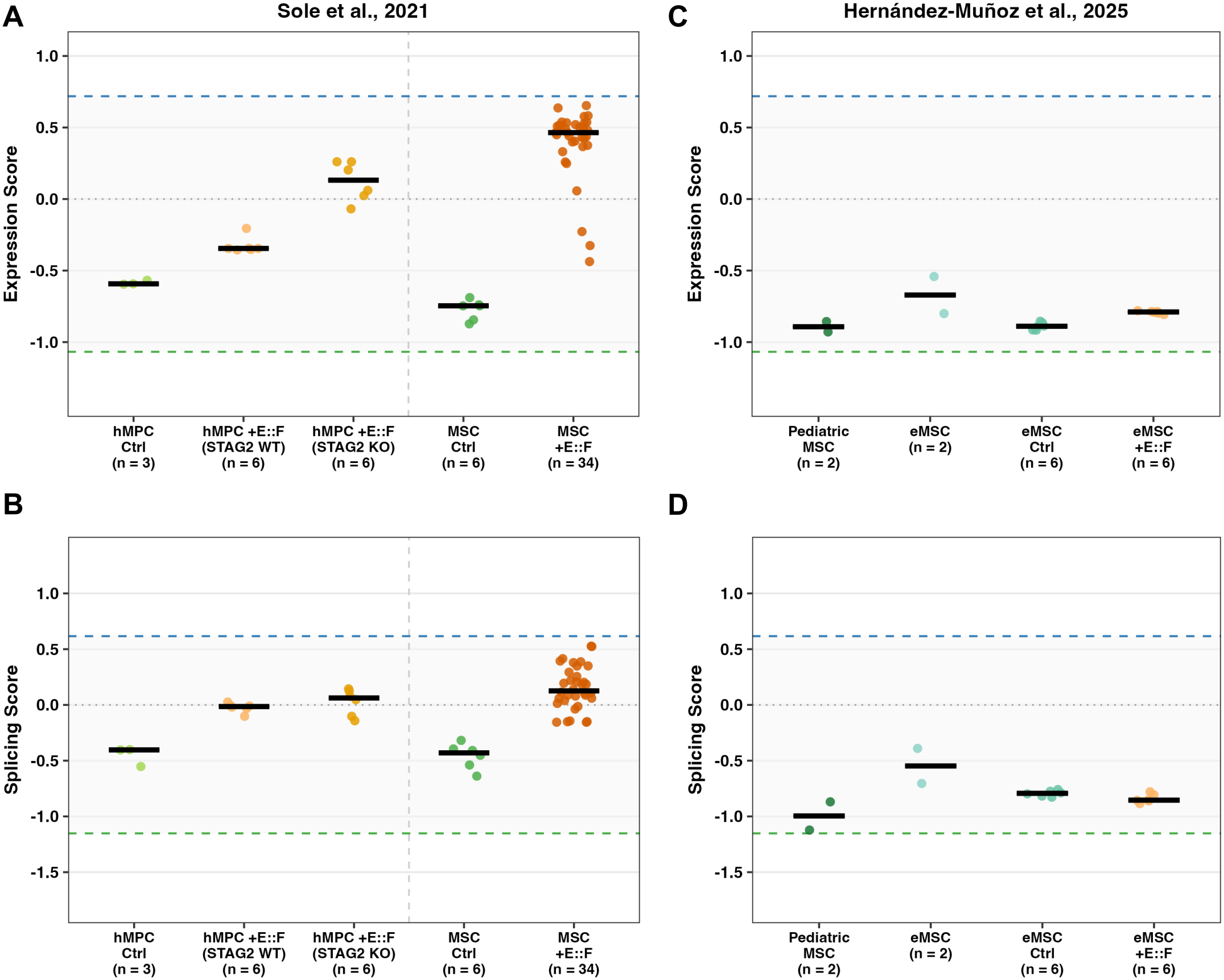
Expression and splicing score projections for published MSC models of Ewing sarcoma. (A, B) CRISPR-engineered translocation models by Sole and colleagues achieve Ewing-like (A) expression and (B) splicing scores. *STAG2*-knockout increases expression scores, but not splicing scores, towards Ewing sarcoma cell lines. (C, D) An EWS::FLI1 overexpression model by Hernández-Muñoz and colleagues remains MSC-like.

In contrast, an embryonic MSC model recently published by Hernández-Muñoz and colleagues^14^ (n = 6 per group) showed minimal transcriptomic reprogramming despite its ability to form tumors *in vivo* (Fig. 2C, D). Because this model could not be maintained in sustained culture, the authors collected RNA at 48 hours post-transduction. Although comparison of the model to control cells yielded a statistically significant difference in expression (p = 0.0022, consistent with their gene set enrichment analysis), the shift represented only 5.4% of the MSC-to-Ewing span, and splicing shifted slightly away from Ewing cell lines (Δ = -2.6%, p = 0.065). Earlier published overexpression models were profiled by microarrays^15,17^ and, thus, could not be evaluated using this benchmark. Together, these data suggest that while it is possible to achieve a Ewing-like transcriptomic state in MSCs, evidence of transcriptomic reprogramming in existing overexpression models is insufficient.

### Establishing an ectopic EWS::FLI1 MSC overexpression model

Prior work by Miyagawa and colleagues demonstrated that Rb inactivation via HPV16 E7 expression along with immortalization via human telomerase (TERT) could increase EWS::FLI1 tolerance^15^. To recreate their model, we obtained the same immortalized UE7T13 line and an additional clone, UE7T9, and retrovirally overexpressed EWS::FLI1 in both lines. By days 17-19 post-transduction, we saw little ectopic EWS::FLI1 (<15% expression level compared to Ewing cell line TC32) (Fig. 3A). Work by Lessnick and colleagues suggested that EWS::FLI1 induced a p53-dependent growth arrest in fibroblasts^21^. Thus, we next tested the effects of combined p53 and Rb inactivation via HPV16 E6 and E7 expression along with immortalization with TERT (hMSC-E6E7T). In this background, EWS::FLI1 expression was maintained at day 19 (∼40% of TC32) (Fig. 3A). With extended culture, hMSC-E6E7T cells maintained ectopic EWS::FLI1 expression, did not fully lose STAG2 and CDKN2A expression, and upregulated CD99, consistent with a Ewing-like phenotype (Fig. 3B). The hMSC-E6E7T model also formed robust colonies in soft agar (Fig. 3C). EWS::FLI1 also potently activated an NR0B1 transcriptional reporter and localized predominantly to the nucleus (Fig. 3D, E).

**Figure 3.**
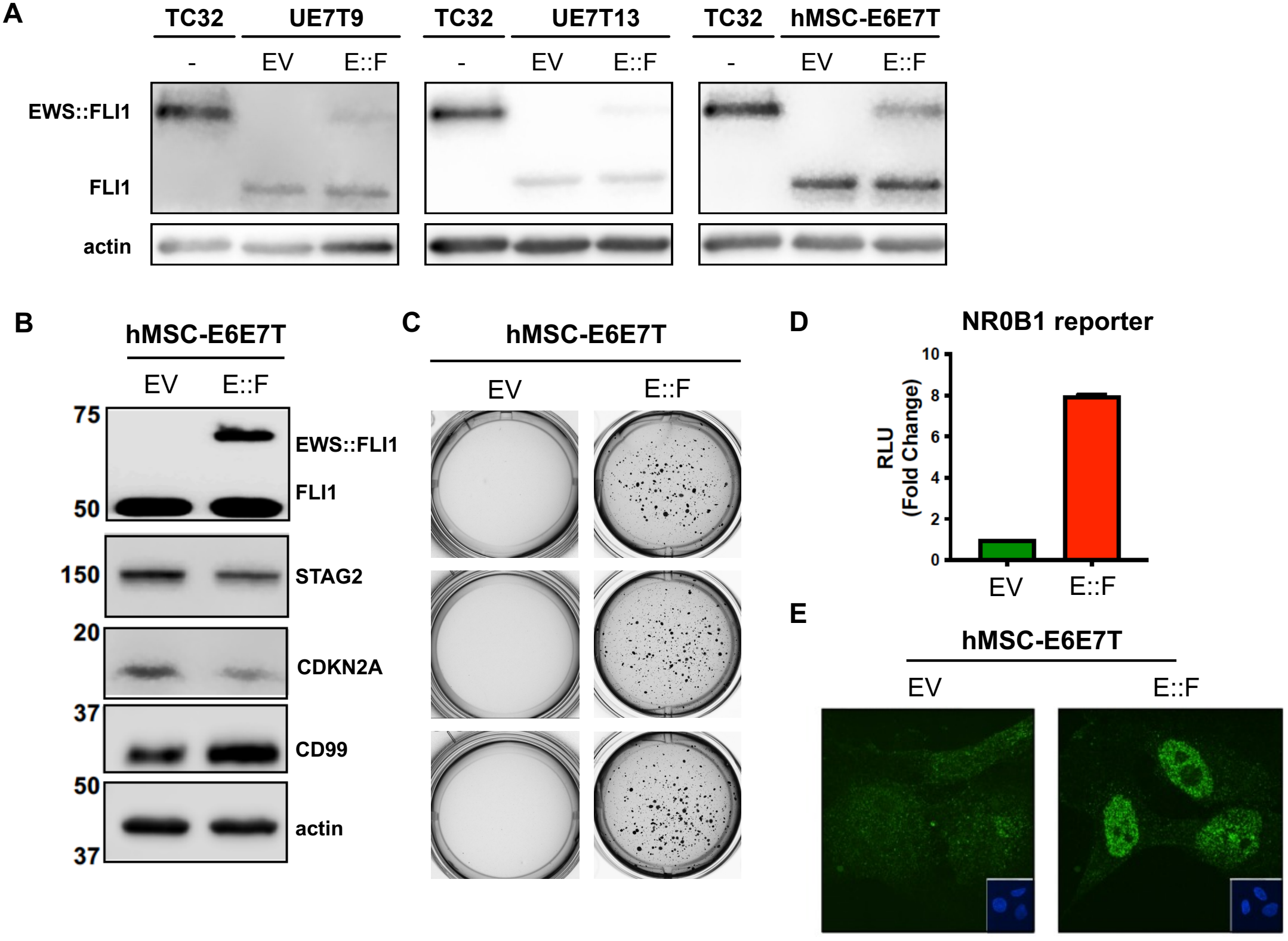
Establishing an EWS::FLI1 overexpression model of Ewing sarcoma in immortalized MSCs. (A) Expression of ectopic EWS::FLI1 in three MSC lines at days 17–19 post-transduction with a retrovirus encoding EWS::FLI1. (B) Western blot showing the EWS::FLI1, STAG2, CDKN2A and CD99 expression in hMSC-E6E7T with EWS::FLI1 or EV. Actin was used as a loading control. (C) Anchorage-independent growth assays showing colony formation in hMSC-E6E7T with EWS::FLI1. (D) An NR0B1 promoter activity luciferase reporter was evaluated for EWS::FLI1-dependent transcriptional activity in hMSC-E6E7T with EWS::FLI1 cells. (E) Confocal microscopic images of hMSC-E6E7T with 3HA-EWS::FLI1 or EV showing HA-tagged proteins in green, DAPI (Blue). Images are taken at 60x on Nikon SoRa Spinning Disk Microscope.

### EWS::FLI1 expression in hMSC-E6E7T cells recapitulates molecular features of Ewing sarcoma

To determine whether this phenotypic transformation was accompanied by molecular reprogramming towards Ewing sarcoma, we performed poly(A)-selected RNA-seq on hMSC-E6E7T cells transduced with empty vector (EV) or EWS::FLI1 (E::F) (n = 2 per group) and projected their expression and splicing scores (Fig. 4A, B). EWS::FLI1 induced a substantial shift towards Ewing cell lines in terms of both expression (Δ = 40%, Fig. 4A) and splicing (Δ = 38%, Fig. 4B), robustly outperforming the embryonic MSC overexpression model (Fig. 2C, D). Strikingly, despite retaining STAG2 and wildtype FLI1 expression, the hMSC-E6E7T model achieved expression and splicing scores comparable to *TP53/CDKN2A/STAG2*-null hMPC translocation clones derived by Sole and colleagues (Fig. 2A, B; Fig. 4A, B).

**Figure 4.**
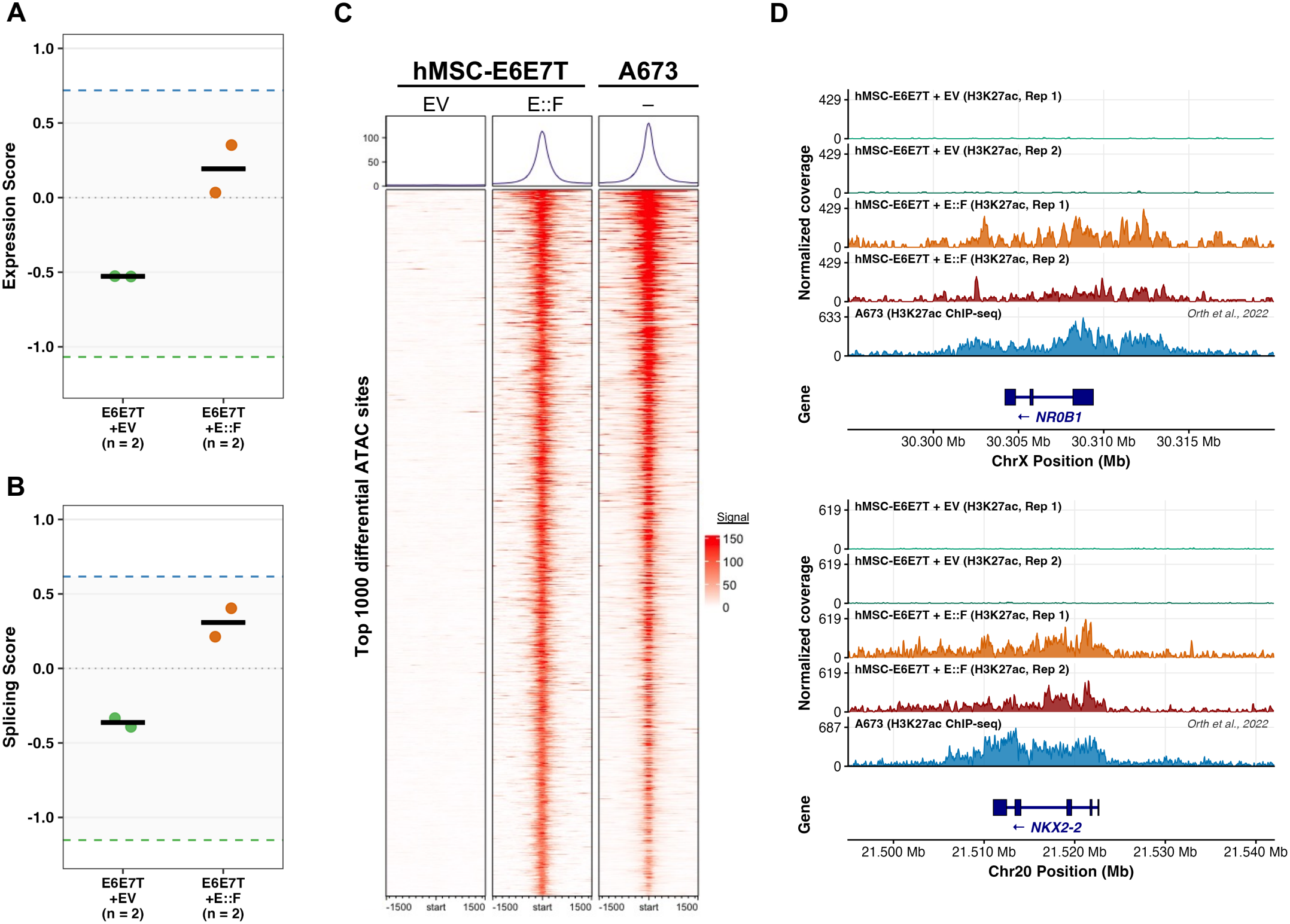
The hMSC-E6E7T model recapitulates molecular features of Ewing sarcoma. (A, B) EWS::FLI1 expression in the hMSC-E6E7T background shifts both (A) expression and (B) splicing scores away from MSCs (dashed green line) and toward Ewing cell lines (dashed blue line). (C) EWS::FLI1 expression induces opening of chromatin at sites that are closed in empty vector-transduced MSCs and open in the Ewing sarcoma cell line A673. (D) EWS::FLI1 expression induces H3K27ac at target loci *NR0B1* and *NKX2-2* that are also marked by H3K27ac in A673 cells.

We further characterized the hMSC-E6E7T model for chromatin accessibility (ATAC-seq) and for active cis-regulatory chromatin (H3K27ac CUT&RUN) (Fig. 4C, D). Differential ATAC-seq analysis revealed increased chromatin accessibility at 7,583 sites. The top 1,000 sites were closed in control hMSC-E6E7T cells (EV) and open in both EWS::FLI1-expressing cells (E::F) and the Ewing sarcoma cell line (A673)^22^, suggesting a shift towards a Ewing-like state (Fig. 4C). Similarly, EWS::FLI1 induced *de novo* H3K27ac deposition at canonical EWS::FLI1 target genes, such as *NR0B1* and *NKX2-2*, matching H3K27ac ChIP-seq in A673^23^ (Fig. 4D). Together, these data demonstrate that the hMSC-E6E7T model recapitulates features of Ewing sarcoma at both phenotypic (Fig. 3B-E) and molecular levels (Fig. 4), positioning it as an ideal system for structure-function studies of EWS::FLI1 in a *STAG2*-wildtype background.

## Discussion

The low-complexity domain (LCD) of EWS::FLI1 has long been known to be essential across its many downstream functions (GGAA repeat binding^4,5^, chromatin accessibility^6,24^, enhancer activation^4^, transcription^7,25^). However, early studies establishing this relied on large-scale perturbations of the protein such as mutating all tyrosines to serine^6,7^ or deleting large regions^26^ of the LCD coding sequence. Recent work in other systems has established more precise sequence-encoded principles, or molecular grammar^10–12,27,28^, governing the functional contributions of intrinsically disordered regions. Yet dissecting the detailed molecular grammar of EWS::FLI1’s LCD has been challenging due to limitations in available model systems. Here, we introduce a quantitative transcriptomic (expression and splicing) benchmark and establish a genetically defined MSC background (hMSC-E6E7T) that enables stable EWS::FLI1 overexpression, robust *in vitro* transformation, and recapitulation of a Ewing-like molecular state.

Evaluating engineered tumor cell models necessarily requires comparison with parental and target cell types. Prior studies of Ewing sarcoma models have relied on overlap of statistically significant differentially expressed genes^15^ or gene set enrichment analysis^14^ with tumor markers. However, we show here that pure statistical significance can be misleading, as exemplified by the Hernández-Muñoz embryonic MSC model^14^. To resolve this gap, we developed a quantitative benchmark based on unsupervised factor analysis models trained on RNA sequencing data from donor-derived MSCs and patient-derived Ewing sarcoma cell lines. By incorporating splicing as an orthogonal readout, we can quantitatively assess reprogramming along two axes of EWS::FLI1 function. Furthermore, because this benchmark does not require model retraining, future test samples can be evaluated on a fixed, directly comparable scale.

Although the HPV16 E6/E7 and TERT genetic background in our system is artificial, genetic bypass of the p53 and Rb checkpoints appears to be a common requirement for long-term EWS::FLI1 expression in MSCs. CRISPR-engineered endogenous translocation in MSCs requires dual knockout of *TP53* and *CDKN2A* for isolation of stable clones^19,29,30^, but does not robustly remodel their transcriptomes without additional *STAG2* knockout^19^. However, most patient tumors (∼80-90%) are *STAG2*-wildtype^31–34^. In contrast, our hMSC-E6E7T model retains STAG2 expression and residual CDKN2A with retroviral introduction of wildtype EWS::FLI1 while achieving comparable global reprogramming of gene expression and splicing. Importantly, because wildtype EWS::FLI1 in hMSC-E6E7T yields a non-saturated state along the expression and splicing axes of our benchmark, this system is amenable to detecting both gain- and loss-of-function variants of the fusion protein.

## Methods

### Cell culture

hMSC were obtained from Lonza and maintained in StemPro MSC SFM supplement CTS and GlutaMax for complete media (Gibco). hMSC cells were grown in the flasks coated with CELLstart (Gibco). hMSC cells were sub-cultured when cell confluency reached 60–80%, cells were in mid-logarithmic phase of growth and cell viability was at least 90%. UE7T9 and UE7T13 cells were obtained from the Japanese Collection of Research Bioresources (JCRB) Cell Bank and cultured in DMEM (Gibco) supplemented with 10% fetal bovine serum (FBS). TC-32 cells were obtained from the National Institutes of Health and cultured in RPMI-1640 (Gibco) supplemented with 10% FBS. All cell lines were grown at 37 °C in 5% CO_2_ and ES cells were passaged every 2–4 days. Cell line integrity was confirmed by fingerprinting and cell lines were mycoplasma negative.

### Plasmids and retroviral transduction

hMSC-E6E7T were generated by transducing primary bone-marrow derived MSCs from Lonza with Human Papilloma Virus (HPV) E6 and E7 proteins via pLXSN-16E6E7 and human Telomerase Reverse Transcriptase (hTERT) via pBABE-puro-hTERT. Both pLXSN-16E6E7 and pBABE-puro-hTERT were gifts from Dr. Xuefeng Liu^35^. These modified hMSC-E6E7T cells were then transduced with 3xHA tagged EWS::FLI1 cloned into the pBABE-Blast retroviral expression vector. SD3443 retrovirus packaging cells were transfected with pLXSN vectors or pBABE-puro / Blast vectors using X-treme Gene 9 DNA Transfection reagent (Sigma) as instructed. Culture supernatants containing retrovirus were collected 60 hours after transfection. UE7T9 and UE7T13 cells were transduced with the same pBABE-Blast empty vector or EWS::FLI1 retroviral constructs.

### Anchorage independent growth assay

The ability of transfected cell lines to divide in the absence of anchorage was determined by scoring the number of colonies formed in 0.4% agarose supplemented with 10% fetal bovine serum (with a 0.6% agarose underlay). Colonies larger than 100 μm were counted after 4–5 weeks in culture.

### Luciferase reporter assay

hMSC-E6E7T cells were transfected with pBABE-EWS-FLI1 or empty vectors along with NR0B1 reporter plasmid. At about 48 h post-transfection, cells were lysed with passive lysis buffer and luciferase activity was assessed according to manufacturer’s suggestion (Promega Luciferase Assay Systems E1960). Cell lysate luciferase activity levels were standardized to Renilla activity from a non-affected promoter and plotted as relative luciferase activity (RLU).

### Immunofluorescence

Cells were seeded at 100,000 cells per well in 12-well plates on sterilized, collagenized coverslips. After 24 h, the cells were fixed in 10% formalin for 5 min and then washed with Phosphate-Buffered Saline (PBS). Cells were then treated with 0.5% Triton X-100 for 15 min to permeabilize the nuclei and washed 3 times with PBS. An amount of 5% Bovine Serum Albumin (BSA) was added for a 1 h incubation to eliminate non-specific binding, and a signal enhancer was added for 30 min to reduce charge-linked fluorescent background. Primary antibodies were diluted in 0.5% BSA and incubated with coverslips overnight. Cells subsequently underwent 3 PBS rinses followed by a 1 h incubation with fluorophore conjugated secondary antibodies protected from light. The coverslips were then rinsed with PBS and treated with 300 nM DAPI solution for 5 min, followed by mounting with Diamond Prolong Antifade onto glass slides. After curing for 48 h, the slides were imaged at 60X magnification with immersion oil on a Nikon SoRa Spinning Disk Microscope. The images were processed with denoise and deconvolution NIS Elements (Version 5.41.01) software.

### Unsupervised transcriptomic factor analysis

Separate factor analysis models were trained on gene expression and splicing profiles from poly(A)-selected RNA-seq of primary donor-derived MSCs and Ewing sarcoma cell lines in *mofaflex* using a Horseshoe weight prior. A custom beta-binomial distribution was used to model splicing junction inclusion and total counts. A Gaussian distribution was used to model *DESeq2* (design = ∼1) variance-stabilizing transformed counts. Held-out samples were projected onto frozen model parameters using the Moore-Penrose pseudoinverse (expression) and beta-binomial maximum a posteriori estimation (splicing). Projected EWS::FLI1 knockdown samples were first filtered for ≥60% knockdown efficiency. Group comparisons (n ≥ 3) were performed using exact two-sided Wilcoxon rank-sum tests, and effect sizes (Δ) were expressed as a percentage of the span between means of MSC and Ewing training samples.

### RNA-seq

Total RNA was extracted using an RNeasy Mini Kit (Qiagen) with on-column DNase digestion and submitted to Novogene (Sacramento, CA) for poly(A)-selected, stranded library preparation and paired-end sequencing (50 million read pairs, 2 × 150 bp) on an Illumina NovaSeq 6000.

### Expression and splicing quantification from short-read RNA-seq

RNA-seq libraries were quantified for transcript abundance and alternative splicing using *langur* v1.5.0^36^ using the GENCODE v50 basic reference transcriptome. Downstream splicing analyses were restricted to cassette exon (CE) and retained intron (RI) nodes.

### Assay for Transposase-Accessible Chromatin by sequencing (ATAC-seq)

Active Motif ATAC-seq Express Kit (Cat # 53157) was carried out following the manufacturer’s instructions using the reagents provided in the kit. In summary, hMSC-E6E7T with EWS::FLI1 or empty vector (EV) cells (1 × 10^5^) were washed in ice-cold 1X PBS, then lysed in ice-cold “ATAC Lysis Buffer”, and centrifuged for 10 min at 4 °C. Tagmented DNA was prepared from the cell lysates and purified via DNA purification beads. DNA libraries were prepared from tagmented DNA amplified via PCR using Q5 Polymerase and i7 and i5 Indexed Primers under the following thermocycling conditions: 72 °C for 5 min, 98 °C for 30 sec, 10 cycles of: 98 °C for 10 sec, 63 °C for 30 sec, 72 °C for 1 min, then 10 °C hold. PCR-amplified libraries were cleaned using magnetic DNA purification beads (provided in kit). DNA libraries were then quantified using a high-sensitivity Qubit dsDNA Quantification Assay kit (Thermo Scientific, Cat# Q33230). Individual libraries were constructed for each sample and submitted for paired-end sequencing (Novogene).

### Cleavage under targets and release using nuclease (CUT&RUN)

The CUTANA ChIC/CUT&RUN Assay Kit EpiCypher (#14-1048) was carried out following the manufacturer’s instructions. Briefly, hMSC-E6E7T with EWS::FLI1 or empty vector (EV) cells were centrifuged at 600 × g for 3 min, and cell pellet (5 × 10^5^) resuspended in 100 μl of nuclear extraction buffer. 0.5 ng of Escherichia coli Spike-in DNA was added per reaction to obtain 1%–5% of total read counts in sequencing data to use as a normalization factor. The extracted nuclei were then processed per the described manufacturer’s CUT&RUN protocol. Eluted CUT&RUN DNA was quantified using High Sensitivity (HS) Qubit (Invitrogen). Sequencing libraries were prepared using the CUTANA™ CUT&RUN Library Prep Kit (version: Primer Set 1) (EpiCypher #14-1001) with 8-bp dual-indexing (i5 and i7 adapters), generating fragments with an average size of ∼ 300 bp (approximately 170 bp insert plus sequencing adapters). Individual libraries were constructed for each sample and submitted for paired-end sequencing (Novogene).

### Analysis of ATAC-seq, CUT&RUN, and ChIP-seq

ATAC-seq, CUT&RUN, and ChIP-seq reads were trimmed and filtered using *fastp*^37^. Reads were aligned to hg38 using *chromap*^38^. Peaks were called using *lanceotron*^39^. Differential accessibility analysis was performed using *DiffBind*^40^.

### Western blotting

Cells were lysed in RIPA buffer, sonicated, and cleared via centrifugation. Protein concentration was determined using a DC Lowry kit (BioRad). Equal amounts of lysate were supplemented with Laemmli sample buffer and run on a 4-20% gradient polyacrylamide gel. Proteins were transferred to a PVDF membrane using a Transblot Turbo (BioRad). Blots were blocked in 5% nonfat milk dissolved in TBST, washed with TBST, and incubated with a 1:1000 dilution of FLI1 (abcam, ab133486) antibody overnight at 4°C. Anti-rabbit HRP (abcam) was used as a secondary antibody at a 1:2000 dilution for 1 hour at room temperature. Actin-HRP (abcam) was used at 1:10000 dilution for 1 hour at room temperature.

### RT-PCR

RNA was isolated from cells using an RNeasy Mini Kit (Qiagen) and quantified using a NanoDrop 2000C (Thermo). cDNA was synthesized from 1 µg of RNA using Superscript VILO (Invitrogen) and diluted 1:5 in nuclease-free water. PCR was performed for 35 cycles using 2X Q5 HiFi PCR Master Mix (NEB), 0.5 µM of appropriate primers, and 5 µL of diluted cDNA per reaction. PCR products were run on a 2% agarose gel at 125 V and imaged using an Odyssey FC (Licor) with SYBRsafe dye (Invitrogen).

## Data availability

Accession numbers for public RNA-seq, ATAC-seq, and ChIP-seq datasets are in Supplementary Table S1.

---

**Figure S1.**
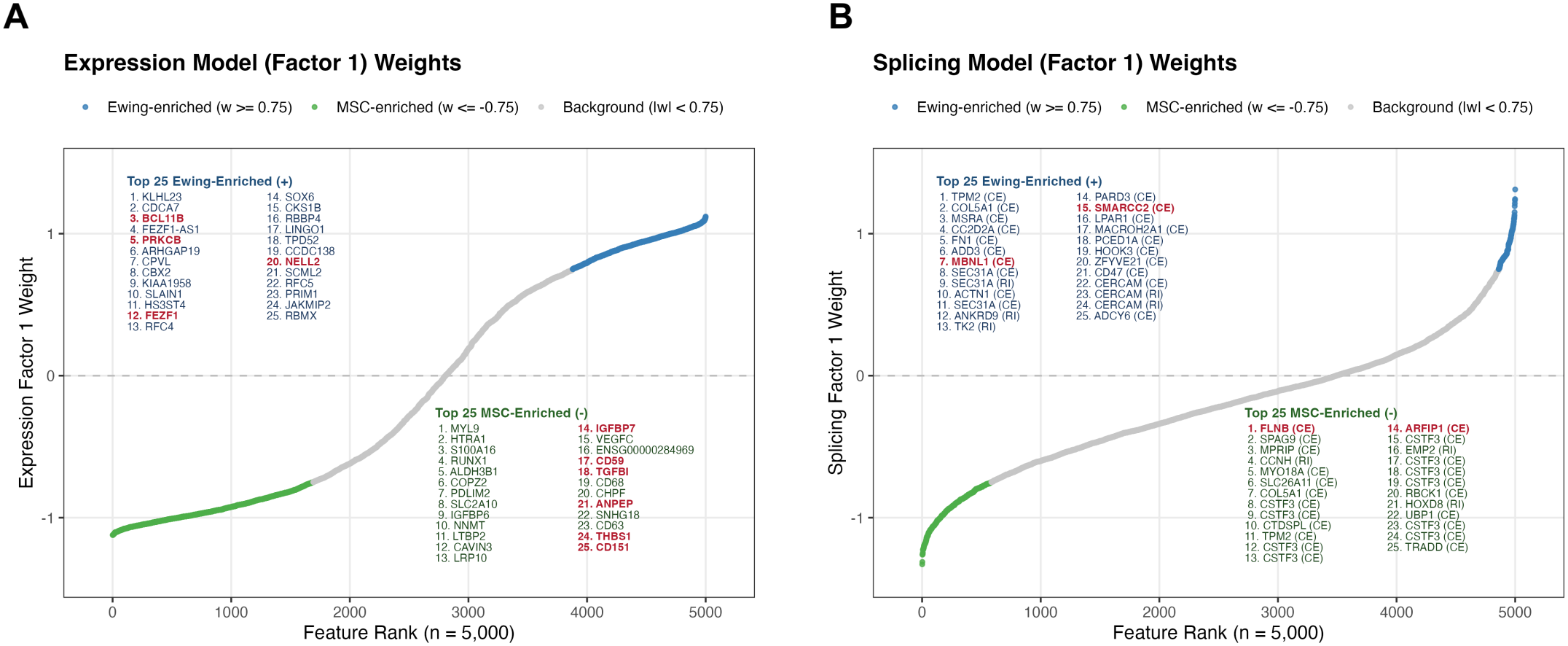
Factor analysis model weights. (A) Expression and (B) splicing model feature weights. (A) Genes labeled in red correspond to known EWS::FLI1 transcriptional targets, MSC surface markers, and EWS::FLI1-repressed mesenchymal genes. (B) Events labeled in red were confirmed by RT-PCR in Figure 1B.

